# How far are we from a *Drosophila* telomere-to-telomere assembly?

**DOI:** 10.64898/2026.12.05.771616

**Authors:** A. Bernardo Carvalho, J.J. Emerson, Fabiana Uno, Mahul Chakraborty, Harsh Girish Shukla, Amanda M. Larracuente, Gary Karpen, Doris Bachtrog, Bernard Y. Kim, Romain Lannes, Yukiko M. Yamashita, Andrew G. Clark

## Abstract

Telomere-to-telomere (T2T) assemblies are quickly becoming the standard for reference genomes, yet *Drosophila melanogaster*, a premier genetic model organism, still lacks one. Here we discuss the main factors hampering a *Drosophila* T2T assembly (namely, the abundance of certain simple satellites in the genome and the strong sequencing bias against them) and suggest how these obstacles can be overcome or circumvented. We also show that brute force alone cannot solve the problem: a recent dataset with ∼1,000× coverage yielded an assembly that is still far from T2T. This sequencing bias also occurs in other organisms, including humans; hence, beyond the intrinsic value of a *Drosophila* T2T assembly, the technological improvements required to achieve it will benefit genomics in general. With its small genome and large arrays of well-characterized satellites, *Drosophila* is uniquely suited for developing truly unbiased sequencing and assembly.

## Introduction

Telomere-to-telomere (T2T) assemblies are becoming the standard for reference genomes (Phillippy et al. 2026), and they are now available for humans and several major genetic models, including mouse, rat, *C. elegans*, zebrafish, maize and the silkworm *Bombyx mori* (Nurk et al. 2022; Chen et al. 2023; Li et al. 2024; Liu et al. 2024; Ichikawa et al. 2025; Okendo et al. 2025; Li et al. 2026). *Drosophila melanogaster* is a notable exception. It was the second multicellular organism to be sequenced (Adams et al. 2000), has a compact genome (∼200 Mb, about 15 times smaller than the human genome), and is a premier genetic model organism (Ozturk-Colak et al. 2024). Yet no *Drosophila* chromosome has been sequenced telomere-to-telomere. Its genome assembly (strain iso-1) has undergone successive improvements since its initial release in 2000 (Adams et al. 2000), culminating in Release 6 (“R6”; Hoskins et al. 2015; Ozturk-Colak et al. 2024). While the euchromatic portion is essentially complete in R6, save for the recently closed histone cluster gap (Shukla et al. 2025), substantial gaps remain in heterochromatic regions, especially on the Y chromosome (Chang and Larracuente 2019). This delay in approaching a *Drosophila* T2T assembly is likely due to the bias of current sequencing technologies against certain simple satellites (Shukla et al. 2025; Carvalho et al. 2026a; Carvalho et al. 2026b). Here we examine the prospect of achieving a *Drosophila* T2T assembly. One recent attempt relied on brute-force deep sequencing (∼1,000× coverage); we show that the resulting assembly remains incomplete, missing many sequences embedded in heterochromatin despite its exceptional sequencing depth. Our analysis supports the existence of this bias against simple satellites and outlines strategies to achieve a truly T2T *Drosophila* assembly.

## Results and Discussion

### The brute-force approach

Liu et al. (2025) recently sequenced the Canton-S strain, a foundational resource in *Drosophila* genetics alongside iso-1, Oregon-R, Samarkand, and *w*^*1118*^. The authors employed unusually deep sequencing (967× ultra-long Nanopore, 107× PacBio HiFi, 149× short paired-end reads and 191× Hi-C), and reported closing most of the gaps and approaching complete genome representation. The resulting “near-T2T” (nT2T) assembly reportedly shows marginal improvements over R6 in gene content (BUSCO score) and contains only 18 gaps. However, upon closer examination, we found that at least 25 single-copy protein-coding genes are either completely absent from the nT2T assembly or are missing more than half of their coding sequence (Table 1). These genes are distributed across all chromosomes, and most lie within heterochromatic regions.

**Table 1.** Gene coverage of the Canton-S nT2T assembly. Columns 5-7 were retrieved from FlyBase (Ozturk-Colak et al. 2024). The map position of *Gpa2* was inferred from synteny with *klhl10*.

| **Gene** | **CDS Size** | **% nT2T assembled** | **Hetero-chromatic** | **Map** | **Cyto. band** | **Genome coordinates** |
|---|---|---|---|---|---|---|
| *CG1304* | 783 | 0 | no | 1-65 | 19E5 | X:20964527..20965419 |
| *TotE* | 405 | 0 | no | 2-54 | 38A7 | 2L:19912938..19913516 |
| *CG31816* | 294 | 0 | no | 2-52 | 36A4 | 2L:16542546..16543263 |
| *mthl8* | 1479 | 0 | no | 3-1 | 61A5 | 3L:22428..26308 |
| *WDY* | 3210 | 0 | yes | Y | h13-h15 | Y:2273422..2487777 |
| *kl-5* | 13680 | 0 | yes | Y | h2-h3 | Y:22250..137486 |
| *kl-3* | 13782 | 0 | yes | Y | h8-h8 | Y:336381..563165 |
| *CCY* | 4002 | 0 | yes | Y | h24-h25 | Y:3649996..3666928 |
| *PRY* | 3744 | 0 | yes | Y | h1-h9 | Y: 146092..192020 |
| *CG41561* | 1320 | 0 | yes | Y | ? | 211000022280328:7386..9527 |
| *ORY* | 2745 | 0 | yes | Y | h21-h24 | Y:3561745..3618339 |
| *Pp1-Y1* | 954 | 0 | yes | Y | h1-h4 | Y:9833..10786 |
| *klhl10* | 2304 | 0 | yes | 2-? | ? | Unmapped_Scaffold_8_D1580_D1567:53442..85529 |
| *Gpa2* | 390 | 0 | yes | 2-? | ? | Unmapped_Scaffold_8_D1580_D1567:3093..3557 |
| *CG40498* | 807 | 0 | yes | 2-55 | 41A1 | 2R:924636..951252 |
| *rl* | 1131 | 0 | yes | 2-55 | 41A1 | 2R:1071462..1125927 |
| *CG40191* | 1191 | 0 | yes | 2-55 | 41A1 | 2R:1264140..1267747 |
| *Yeti* | 726 | 0 | yes | 2-55 | 41A1 | 2R:1343403..1345119 |
| *l(2)41Ab* | 2673 | 36 | yes | 2-55 | 41A1 | 2R: 1349392..1443935 |
| *Gfat1* | 2085 | 0 | yes | 3-47.1 | 81F5 | 3R:4126442..4137882 |
| *CG42402* | 2244 | 0 | yes | 3-47.1 | 81F5 | 3R:4077939..4104326 |
| *CG40198* | 555 | 0 | yes | 3-47.1 | 81F5 | 3R:4160610..4162235 |
| *Cadps* | 4605 | 0 | yes | 4-0 | 102E1 | 4:1230837..1271759 |
| *Dyrk3* | 2487 | 0 | yes | 4-0 | 102D6 | 4:1225089..1230713 |
| *Mitf* | 2193 | 0 | yes | 4-0 | 102D6 | 4:1198852..1224467 |

Besides missing genes, the nT2T assembly fails to capture any chromosome in a single contiguous sequence. The authors themselves acknowledged that nT2T recovered only 6.27 Mb of the heterochromatic Y chromosome, less than half the 14.6 Mb recovered by Chang and Larracuente (2019). It also lacks ∼11% of the X chromosome and autosomes (20 of the expected 175 Mb), and ∼70–75% of chromosome 4, almost entirely in heterochromatic regions (Locke and McDermid 1993; Ellis et al. 2014). Although the (AAGAG)_n_ satellite comprises ∼11 Mb of the *D. melanogaster* genome (Lohe et al. 1993), it is represented by only 9 kb in nT2T. Compared with other recent assemblies, the nT2T assembly shows lower *k*-mer completeness (98.0% vs. 99.3-99.4%) and similar single-copy BUSCO scores (99.39% vs. 99.39-99.45%), along with a base-level error rate roughly 10 to 40 times higher (QV 40.2 vs. 49.9-56.1; Table 2; Rhie et al. 2020; Huang and Li 2023). Together with the missing genes (Table 1), these shortcomings place the nT2T assembly closer to an incremental improvement than to a T2T assembly.

**Table 2.** Comparison of contig assembly statistics between the nT2T genome assembly and earlier assemblies. Strains A3 and A4 follow DSPR strain naming conventions. Total is the total number of bases reported in NCBI. Y Total is the total number of bases annotated as being Y-linked. Muller refers to the portion of the genome covered by the Muller elements A-F (X, 2L, 2R, 3L, 3R, 4), excluding the Y chromosome. QV is the base-level quality score on a Phred scale as described in Rhie et al. (2020). CSC BUSCOs is the complete single-copy BUSCO score as recalculated using the latest version of compleasm (Huang and Li 2023). K-mer completeness follows Rhie et al. (2020).

| **Strain** | **Source** | **Accession** | **Total** | **Y Total** | **Muller Total** | **All Contig N50** | **Muller Contig N50** | **QV** | **CSC BUSCOs** | **k-mer comp.** | **Date** |
|---|---|---|---|---|---|---|---|---|---|---|---|
| iso-1 | Shukla et al. 2025 | GCA_042606445.1 | 168,533,140 | 15,683,245 | 152,849,895 | 22,967,500 | 24,627,838 | 49.9 | 99.45% | 99.3% | Oct 4, 2024 |
| A3 | Shukla et al. 2025 | GCA_042606455.1 | 172,450,106 | 17,032,472 | 155,417,634 | 21,502,303 | 24,426,956 | 55.3 | 99.39% | 99.3% | Oct 4, 2024 |
| A4 | Shukla et al. 2025 | GCA_042606465.1 | 170,221,231 | 16,393,251 | 153,827,980 | 21,534,102 | 24,540,696 | 56.1 | 99.41% | 99.4% | Oct 4, 2024 |
| Canton-S | Liu et al. 2025 | GCA_048772135.1 | 161,629,283 | 6,270,620 | 155,358,663 | 21,927,606 | 21,927,606 | 40.2 | 99.39% | 98.0% | May 1, 2025 |

The massive sequencing effort employed by Liu et al. (2025) would be expected to yield a complete genome for essentially any organism. For example, the usual recipe for T2T assembly of human genomes combines ∼30–40× HiFi and ∼30× UL-ONT with Hi-C (Cheng et al. 2024; Antipov et al. 2025). Why did it fail in *Drosophila*?

### PacBio and Nanopore have a strong sequencing bias against some simple satellites

The limitations of the nT2T assembly can be explained by a pervasive sequencing bias: the two current long-read technologies, Oxford Nanopore and PacBio HiFi, systematically fail to sequence certain simple satellite repeats such as (AAGAG)_n_ and (AATATAT)_n_ (Carvalho et al. 2026a; Carvalho et al. 2026b). This failure probably results from the formation of “non-B” DNA structures such as triplex DNA and hairpins during sequencing. Exons adjacent to these satellite blocks, as found in some *Drosophila* heterochromatic genes, may be lost or sequenced at extremely low coverage. Consistent with this explanation, the raw Nanopore and PacBio reads generated by Liu et al. (2025) reveal a pattern of “missing exons” (Fig. 1) nearly identical to that reported by Carvalho et al. (2026a). Although both PacBio and Nanopore are affected by the sequencing bias, PacBio is affected much more strongly: HiFi coverage typically drops to zero before the satellite blocks, whereas Nanopore reads penetrate at most ∼15 kb into them (Fig. 2). A *Drosophila* T2T assembly, however, would require assembling across Mb-sized arrays of these satellites (Lohe et al. 1993). Brute force cannot achieve this.

**Figure 1.**
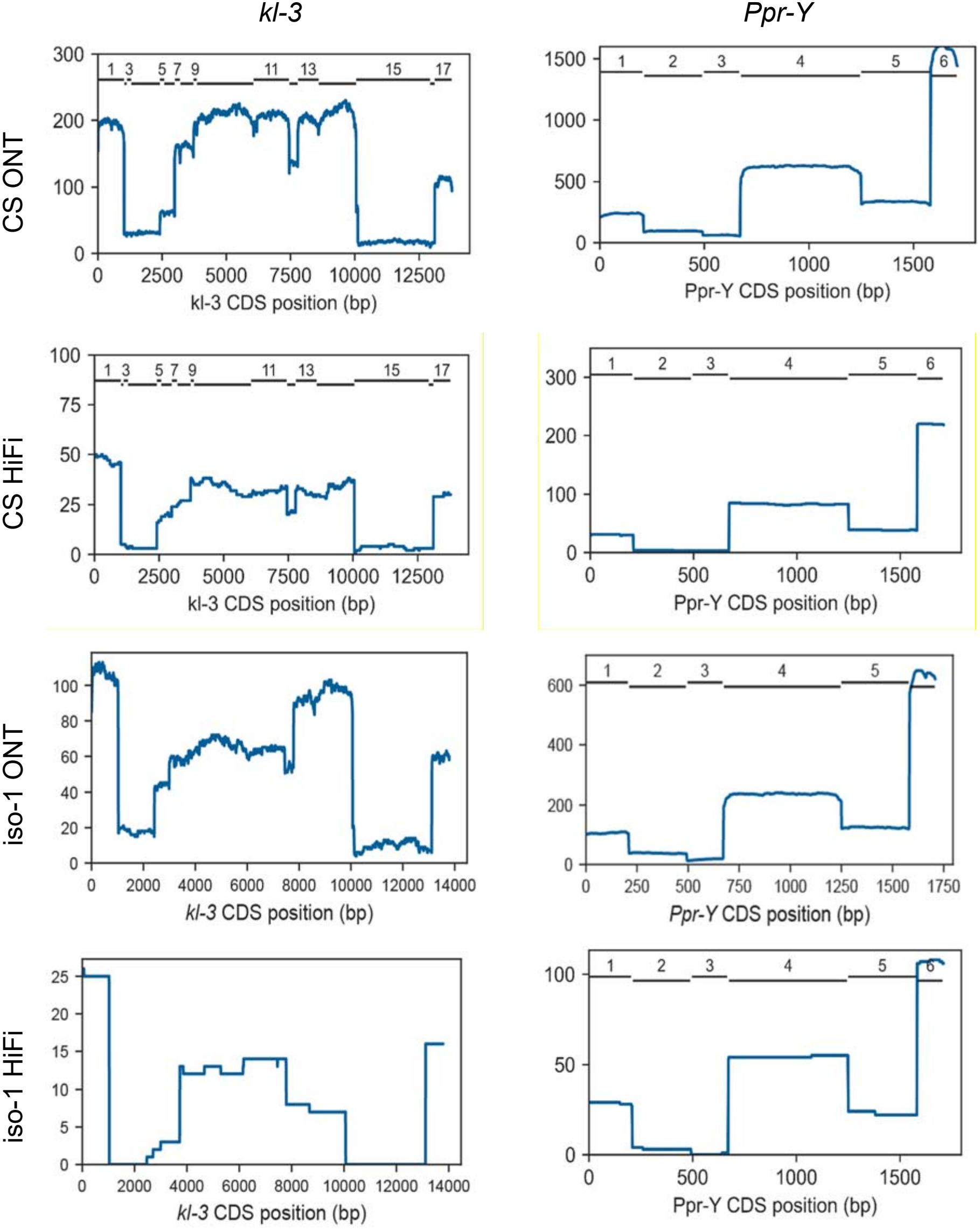
Read coverage of two Y-linked genes in different datasets. Left panels show read coverage of the *kl-3* gene, and right panels show coverage of *Ppr-Y*, for Canton-S ONT reads (top row), Canton-S HiFi (second row), iso-1 ONT (third row) and iso-1 HiFi (bottom row). The numbered bars at the top of the graphs identify the exons. Note the high similarity across sequencing platforms and strains. All datasets generate incomplete assemblies (“missing exons”) of these and other genes. These data indicate that the sequencing bias is a general phenomenon that will need to be solved before *Drosophila* T2T assemblies become possible.

**Figure 2.**
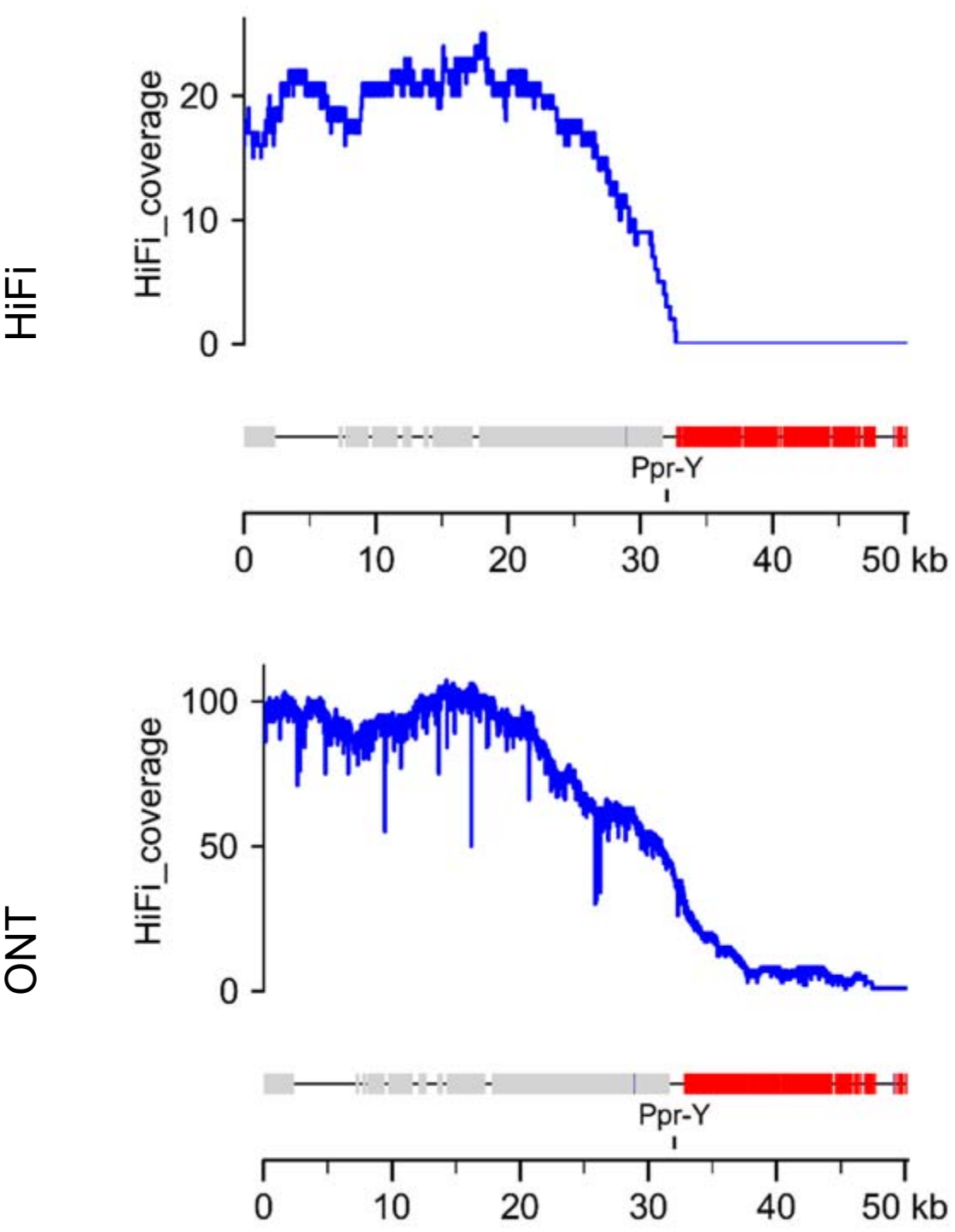
Comparison of satellite bias between HiFi and ONT long reads. Coverage of HiFi (top row) and ONT reads (bottom row) was measured for a region of the *Drosophila* genome (iso-1 strain) containing one exon of the *Ppr-Y* gene (small black rectangle below the gene label), a large (AAGAG)_n_ array (red), and transposable elements (grey). The region was assembled with the Nanopore reads (Kim et al. 2024), and the HiFi reads came from Shukla et al. (2025); see Carvalho et al. (2026b) for details. Note that HiFi read coverage drops to zero before entering the satellite block, whereas ONT reads penetrate about 15 kb into it, albeit with decreasing coverage. The size of the complete array is unknown, but can reach several Mb (Bonaccorsi and Lohe 1991; Lohe et al. 1993). Figure modified from Carvalho et al. (2026b).

PacBio and Nanopore are generally considered nearly free of sequencing bias, so the skeptical reader may ask how such a strong bias could have gone undetected. In fact, there were at least two previous reports: (i) Carvalho et al. (2016) noticed that several single-copy Y-linked exons flanked by simple satellites could not be assembled in the first *Drosophila* PacBio dataset (Kim et al. 2014); (ii) in the first human T2T assembly, Nurk et al. (2022) noticed that small blocks of GA-rich sequences, such as a 256-bp (AAAGG)_n_ array on human chromosome 8, caused assembly breaks because HiFi coverage was greatly reduced; these gaps were closed using Nanopore, which proved more robust (see also Fig. 2).

The problem of sequencing bias is therefore not restricted to *D. melanogaster*, but its genome has two features that make the problem particularly acute. First, some exons lie very close to simple satellite arrays (Reugels et al. 2000; Fingerhut et al. 2019), producing a conspicuous assembly error, a “missing exon” (Carvalho et al. 2026a). Second, and more importantly, the *D. melanogaster* genome contains orders of magnitude more simple satellite DNA than most other well-studied genomes. For example, the human CHM13 genome contains ∼13 kb of satellites that disrupt sequencing, whereas *Drosophila* contains ∼20 Mb (see Table 4 in Carvalho et al. 2026b). In retrospect, it is not at all surprising that a *Drosophila* T2T assembly has not been achieved: current technologies cannot deliver it.

In the following sections, we discuss how the sequencing bias can be overcome and how a *Drosophila* T2T assembly can be achieved.

### Genome assembler choice can amplify the sequencing bias

We noted that many genes listed in Table 1 were not flagged as problematic in a study that used a shallower raw-read dataset (400× Nanopore; Carvalho et al. 2026a). Furthermore, despite fairly high coverage for several *kl-3* exons in the Canton-S raw reads, none of them were assembled in nT2T (Fig. 1). These observations suggest that the genome assembler, along with the sequencing bias mentioned above, contributed substantially to the missing genes. Liu et al. (2025) used the NextDenovo genome assembler (Hu et al. 2024). Assemblers differ in their tolerance of the satellite-induced coverage bias described above, and *hifiasm* (Cheng et al. 2026) performed better than Verkko (Rautiainen et al. 2023) on such datasets (Carvalho et al. 2026a). When we re-assembled the PacBio HiFi reads of Liu et al. (2025) with *hifiasm*, the number of missing genes fell from 25 to 5 (*mthl8, CG31816, CG1304, Pp1-Y1* and *TotE*). Genes such as *ORY, kl-3* and *kl-5* are now present in the assembly, although incomplete, as in Carvalho et al. (2026a). The remaining five missing genes are largely euchromatic gene family members whose absence from Canton-S short reads suggests genuine biological deletions rather than assembly artifacts. In the original nT2T assembly, this biological signal was obscured by assembly artifacts. Re-assembly with *hifiasm* also substantially improved recovery of putative centromere islands (Chang et al. 2019; Fig. 3), further indicating that the underlying data were not the only limiting factor. Hence, the assembly choices made by Liu et al. (2025) amplified the inherent limitations of current sequencing technologies. We therefore recommend that future attempts at a *Drosophila* T2T assembly use several assemblers, including *hifiasm*, and compare the resulting assemblies for gene completeness (see next section) and other metrics.

**Figure 3.**
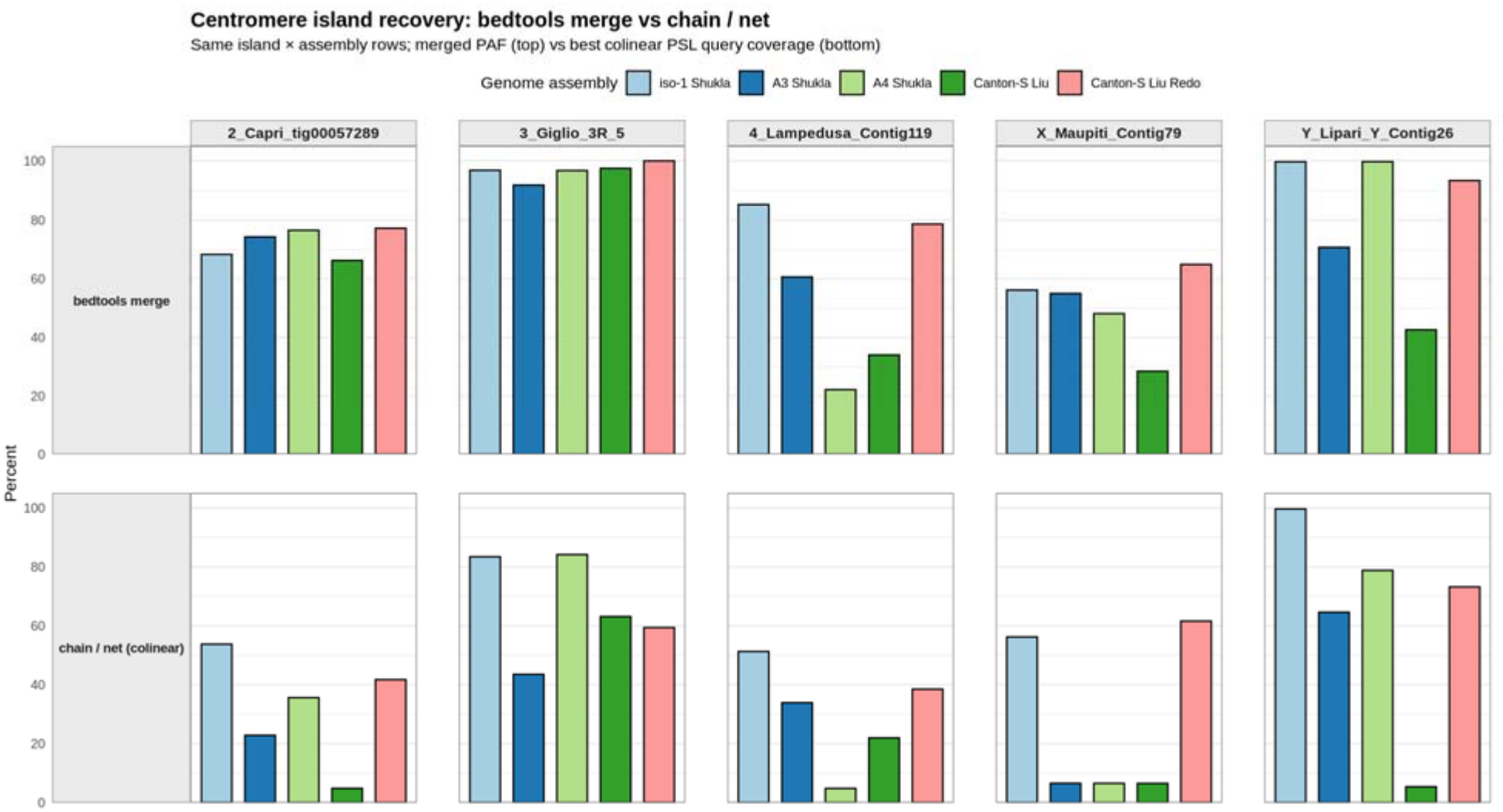
Recovery of centromere islands in Canton-S assemblies. “Canton-S Liu Redo” denotes our reassembly of the reads of Liu et al. (2025) using *hifiasm*.

Until less biased reads become available, another useful assembly approach would be to apply the iterative assembly procedure developed by Chang and Larracuente (2019). The idea is to identify reads that were not incorporated into the first assembly round, possibly because they came from regions of low coverage, and assemble them separately. Notably, this procedure led to the identification of the *Drosophila* centromeres (Chang et al. 2019).

### Assessing genome completeness

Achieving a *Drosophila* T2T assembly will probably require considerable trial and error in both wet-lab and computational work, and this effort will benefit from a quick and reliable method to assess progress. Genome completeness is usually measured using the general-purpose tool BUSCO (Manni et al. 2021), which evaluates only a subset of conserved proteins using tblastn-like searches. For well-annotated organisms such as *Drosophila*, this is inherently less precise and sensitive than direct nucleotide-level comparisons (“blastn-like”) using the full gene set. The value of this simple approach is illustrated by contrasting the BUSCO-based conclusion of Liu et al. (2025) that nT2T marginally outperformed R6 in gene completeness with Table 1, which shows that it is actually missing many genes. This approach also enables identification of truly deleted genes such as *Pp1-Y1*, revealing biologically interesting variation among strains.

### Genome sequencing and polytene tissues

Several *Drosophila* organs, notably the larval salivary glands, have polytene chromosomes. This matters for genome sequencing, particularly for T2T attempts, because polytene chromosomes do not represent the genome evenly: heterochromatic regions, including the whole Y chromosome, are severely under-replicated (Yarosh and Spradling 2014), which biases sequencing coverage. Moreover, polytene cells are not restricted to larvae: they also occur in adult tissues of both sexes. Indeed, Flynn et al. (2020) observed that whole adult *D. virilis* flies contain 40% less heterochromatic satellite DNA than fully diploid tissues (represented by larval imaginal discs). One might assume that 40% under-coverage is not a major problem, since genome assemblers easily accommodate the 50% coverage difference between autosomes and sex chromosomes when the heterogametic sex is sequenced. However, Yarosh and Spradling (2014) showed that stalled replication forks within under-replicated regions of polytene chromosomes cause hundreds of unique deletions. This could introduce spurious structural variation into precisely the regions that are hardest to assemble.

These results suggest that T2T attempts should use DNA from embryos (with the drawback that Y chromosome coverage is ¼ that of the autosomes) or from imaginal discs of male larvae.

### *Drosophila* as a model to study and overcome the sequencing bias

As genomics moves towards T2T assemblies for a wide range of organisms, the sequencing bias against simple satellites will very likely be encountered again and again. It is therefore a problem that must be addressed, and the *D. melanogaster* genome is uniquely suited for doing this, for three reasons. First, the small genome size makes testing different sequencing and assembly protocols (see Concluding remarks) fast and comparatively inexpensive. Second, it contains large arrays of both AT-rich and GA-rich satellites, which likely bias sequencing through different mechanisms (hairpins and triplex DNA, respectively; Carvalho et al. 2026b). Third, the bias produces conspicuous and well-characterized signals, such as “missing exons” and coverage drops near easily mapped single-copy sequences (Fig. 2), which provide clear readouts for developing truly unbiased sequencing and assembly.

### Concluding remarks

Sequencing bias against certain simple satellites is probably the main obstacle to a *Drosophila* T2T assembly. Although no solution exists yet, understanding the problem is important for at least three reasons. First, it prevents genome assemblies from being declared “near-complete” when they are not. Second, without broader recognition of the bias, the technical advances needed to overcome it may be delayed or never pursued. Third, and most importantly, it points to possible solutions. There is now good evidence that the sequencing bias against simple satellites is caused by non-B DNA structures that arise from the single-stranded DNA generated during Nanopore and PacBio sequencing: hairpins, which form within the single strand, and triplex DNA, which forms when the single strand pairs with adjacent double-stranded DNA (Carvalho et al. 2026a; Carvalho et al. 2026b). Removing this single-stranded DNA could therefore reduce or even eliminate the bias. Carvalho et al. (2026b) attempted this by adding single-stranded DNA-binding protein to the Nanopore sequencing mix. Unfortunately, this irreversibly damaged the flow cells, but the principle remains sound, and analogous approaches, such as adding a single-strand-specific nuclease, are promising. Such approaches are best developed and tested by PacBio and Oxford Nanopore themselves, because (i) all reagents are proprietary and of unknown composition; (ii) flow cells and SMRT cells are too expensive for academic laboratories to experiment with under conditions that may destroy them; and (iii) given the growing demand for sequencing diverse species, developing effective solutions ultimately falls to the sequencing companies. We hope they will take up this challenge, enabling further advances in *Drosophila* genomics and in genomics more broadly.

## Methods

### Raw reads

Raw reads came from the following accessions: iso-1 ONT, SRR26246282, SRR22822929, SRR22822930 (Kim et al. 2024); iso-1 HiFi, SRR29479668 (Shukla et al. 2025); Canton-S HiFi, SRR33554835 (Liu et al. 2025); Canton-S ONT, SRR33554830, SRR33554832-SRR33554834 (Liu et al. 2025); Canton-S short reads, SRR33554828 (Liu et al. 2025).

### Genome assembly

Canton-S PacBio HiFi reads were re-assembled using *hifiasm* version 0.25.0-r726 (Cheng et al. 2026) with default parameters.

### Identification of missing genes in Canton-S assemblies

We downloaded the CDS of all *D. melanogaster* genes from FlyBase (file dmel-all-CDS-r6.63.fasta.gz), kept only one isoform per gene, and aligned them with BlastN against the Canton-S nT2T assembly (accession GCA_048772135.1). We used permissive cut-offs (minimum identity 90%; minimum alignment length 20 bp) to accommodate the differences between the reference iso-1 strain (FlyBase CDS file) and Canton-S (nT2T assembly). Custom scripts identified potentially missing genes (>50% missing sequence). Manual curation was then used to confirm the missing genes and to remove spurious hits to paralogous genes.

### Recovery of centromere islands in Canton-S assemblies

Two methods were used to estimate the recovery of the centromere island sequences described in Chang et al. (2019). To identify homologous sequences, minimap2 (Li 2018) was used to map island contigs as queries to assemblies as references. The “bedtools merge” approach is less conservative and simply merges all minimap2 hits across each island contig and chooses the contig with the highest total. The “chain / net (colinear)” approach is far more stringent and uses the UCSC tools to construct the single longest “chain” (colinear collection of HSPs) from the island/assembly mapping.

### Read coverage estimation

Read coverage (*e*.*g*., Fig. 1) was analyzed as described in Carvalho et al. (2026a). Briefly, we used BLASTN to search the CDS of the “missing genes” against databases of sequencing reads (ONT, HiFi, and short reads). The output was processed using a custom Python script that reports the per-base coverage and produces the graphs (read_coverage_CDS_v6.py; available at GitHub [https://github.com/bernardo1963/missing_exons]).

### Contig assembly statistics

The comparisons in assembly statistics (Table 2) relied on the following methods. The base-level quality score on a Phred scale (QV) was calculated as described in Rhie et al. (2020). The complete single-copy BUSCO score (CSC BUSCOs) used the latest version of compleasm (Huang and Li 2023). K-mer completeness follows Rhie et al. (2020).

## Acknowledgements

A.B.C. was funded by FAPERJ–Fundação Carlos Chagas Filho de Amparo à Pesquisa do Estado do Rio de Janeiro, grant CNE2018; CNPq–Conselho Nacional de Desenvolvimento Científico e Tecnológico, grant INCT-EM; and Wellcome Trust, grant 207486Z17Z. F.U. is supported by CAPES–Coordenação de Aperfeiçoamento de Pessoal de Nível Superior, Finance Code 001.

